# When and how does social transmission shape host microbiota diversity?

**DOI:** 10.64898/2026.12.16.774548

**Authors:** Loïc Marrec, Sonja Lehtinen

## Abstract

Empirical studies report that social contacts predict host-associated microbiota composition in some animal populations but not in others, and it remains unclear what determines when social transmission leaves a detectable signature. Combining analytical predictions and stochastic simulations, we address this question with a neutral model of microbiota assembly in which hosts acquire microbes from a shared environmental pool and exchange them along a social contact network. In a population in which all hosts are in contact, environmental immigration sets the overall level of diversity, whereas social transmission enriches individual hosts but makes them alike: it acts as additional immigration, bounded by the diversity already present in the host population. In structured networks, well-connected hosts carry more diverse microbiota and hosts within the same social cluster share more species than hosts within different clusters. Both effects arise only under certain conditions: transmission must be strong enough compared with ecological drift, and environmental immigration weak enough not to erase host-specific signatures. These conditions offer a simple explanation for the mixed empirical evidence and yield testable predictions, notably that social signatures should weaken as environmental exposure increases.

## Introduction

Animals carry complex microbial communities, which are called microbiota. These microbiota are not assembled in isolation. Hosts acquire microbes from their environment, from their parents, and from the individuals they interact with. Over the last decade, social transmission has received particular attention [1]. In wild baboons, members of the same social group share more gut microbes than members of different groups, and grooming partners share more than other group members [2]. Similar associations between social behavior and microbiota composition have been reported in chimpanzees [3], sifakas [4] and wild mice, in which social contact networks predict gut microbiota composition beyond kinship and shared space [5]. In humans, cohabiting family members share microbiota [6], strain-level analyses reveal extensive person-to-person transmission [7], and strain sharing in villages follows social network ties, with socially central individuals being microbially closest to their village [8].

The empirical picture is nevertheless mixed. In nine primate species living in the same forest, gut microbiota composition was shaped by host species, social group and parentage, but not by social relationships among members of a social group [9]. In eastern grey kangaroos, sharing of commensal bacteria was not predicted by social associations [10]. Such contrasting results are difficult to interpret without a theoretical expectation of when social transmission should leave a signature in microbiota.

Hosts do not acquire microbes only from their social partners. They are also continually exposed to microbes from their environment, through food, water, soil and surfaces, and this environmental pool is largely shared by all members of a population, whatever their social relationships. Environmental acquisition is therefore a second route by which hosts can come to resemble one another, independently of social contacts. An absence of social signature could thus reflect weak transmission, but also environmental exposure masking the effect of transmission. Disentangling these possibilities requires understanding how the two routes of acquisition jointly shape microbiota diversity.

Metacommunity ecology provides a natural framework to address this question [11]. Each host can be seen as a local community, connected to other hosts by transmission and to a regional species pool by environmental acquisition. Neutral models, in which all microbial species are ecologically equivalent, have proved useful to quantify the roles of immigration and ecological drift in microbial communities [12–14], and to explore how host population structure affects microbiome diversity within and between hosts [15]. In ecology more generally, neutral theory on networks of local communities has shown that the position of a community in its network shapes its diversity [16, 17]. However, these approaches have not been combined to ask how the balance between environmental and social acquisition, and the structure of host social networks, determine the diversity patterns that microbiome studies measure.

Here, we develop a neutral model of microbiota assembly in which hosts acquire microbes from a shared environmental pool and exchange them along a social contact network. The model is controlled by two quantities: the rate of environmental immigration and the rate of social transmission, each compared with the rate at which ecological drift changes the composition of a host. We combine exact stochastic simulations with analytical predictions, and quantify diversity within hosts, between hosts and in the whole host population. We first consider a population in which all hosts are in contact, to isolate the interplay between immigration and transmission. We then ask how social network structure matters, by asking whether well-connected hosts carry more diverse microbiota and whether hosts of the same social cluster are more alike. We show that both effects arise only for certain combinations of immigration and transmission, which may explain why social signatures are detected in some host populations but not in others.

## Materials and Methods

### Overview

We model the microbiota of a population of *H* hosts. Each host is a local community of microbes, and hosts are linked by social contacts along which microbes are transmitted. Microbes belong to *S* species. The state of the system is the abundance matrix **N**, where *N*_*s,h*_ is the number of microbes of species *s* in host *h*, and *N*_*h*_ = ∑ _*s*_ *N*_*s,h*_ is the total microbial load of host *h*.

Four processes change the state (Figure 1). Within each host, microbes divide and die, with division slowing as the host fills up. Each host also receives immigrants from an environmental pool, representing environmental acquisition, and exchanges microbes with the hosts it is in contact with, representing social transmission.

**Figure 1:**
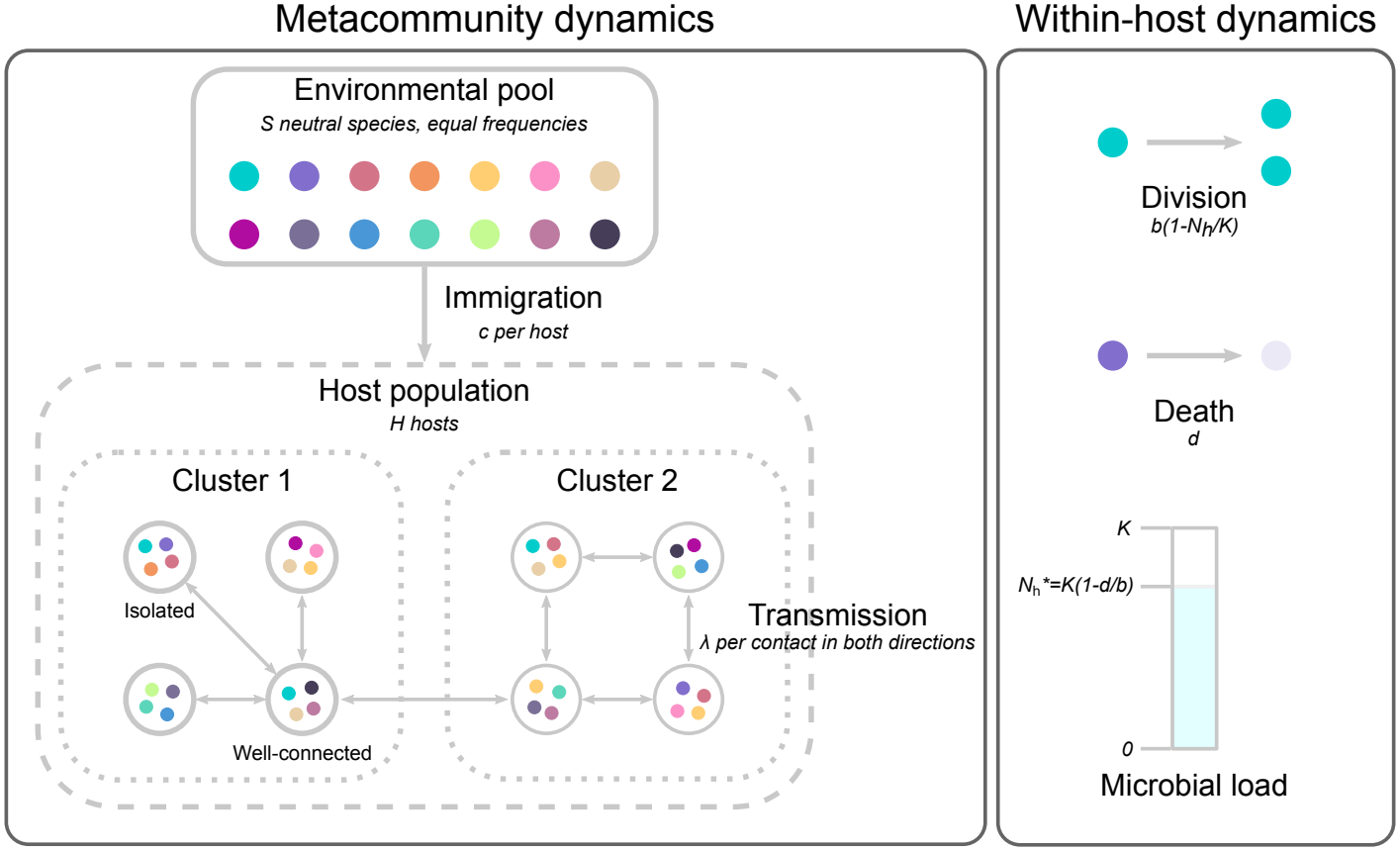
Model of neutral microbiota assembly on a host social contact network. Left, metacommunity dynamics. A population of *H* hosts (gray circles) carries microbes of *S* neutral species (colored dots). Every host receives immigrants from a shared environmental pool, in which all species are equally frequent, at rate *c* per host. Hosts exchange microbes along their social contacts at rate *λ* per contact in each direction, drawn in proportion to their abundance. Because the rate is set per contact, well-connected hosts exchange more microbes than isolated ones. Contacts can be grouped into clusters (dotted boxes), here joined by a single bridge contact. **Right, within-host dynamics**. Each microbe divides into two microbes of the same species at *per-capita* rate *b*(1 − *N*_*h*_*/K*) and dies at *per-capita rate d*, where *N*_*h*_ is the total microbial load of host *h* and *K* its carrying capacity. The load therefore fluctuates around *N*\* = *K*(1 − *d/b*). All species share the same rates. Alt text: Schematic of the model. On the left, an environmental pool containing species of equal frequency supplies immigrants to a population of hosts, shown as circles containing coloured dots that represent microbes of different species. Hosts are linked by arrows representing social contacts along which microbes are transmitted, and are grouped into two clusters joined by a single contact; one host has few contacts and another has many. On the right, within each host, microbes divide and die, and the total microbial load fluctuates around an equilibrium below the carrying capacity.

The model is neutral, meaning that all species have the same division, death, immigration and transmission rates. Species therefore differ only in their labels, and changes in species composition arise from demographic stochasticity (i.e., ecological drift), immigration and transmission alone. Neutrality is not meant as a realistic description of microbiota, but as a null model that isolates the consequences of acquisition routes and social structure.

### Within-host dynamics

Each microbe in host *h* divides at *per-capita* rate *b* (1 − *N*_*h*_*/K*) and dies at *per-capita* rate *d*. Division produces one offspring of the same species, so each host follows logistic growth with carrying capacity *K*. All microbes within a host compete for the same space, regardless of species. Summed over the microbes of species *s* in host *h*, the rates of division and death are

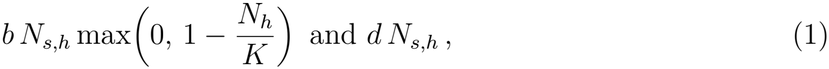

respectively. The factor max(0, ·) keeps the division rate non-negative when immigration or transmission push a host above *K*. Without immigration and transmission, the load never exceeds *K*, so this factor has no effect: the load follows logistic dynamics and fluctuates around the stable equilibrium *N*\* = *K*(1 − *d/b*), which requires *b > d*.

### Immigration from the environment

Each host receives immigrants from an environmental pool at rate *c*. The pool contains all *S* species at equal frequencies and does not change over time, so species *s* enters host *h* at rate *c/S*. Immigrants are added to the host whatever its current load; their only influence on the resident microbes is through the load *N*_*h*_, which slows division.

### Transmission between hosts

Social contacts are described by a symmetric adjacency matrix **A**, with 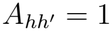 if hosts *h* and *h*′ are in contact and 0 otherwise. Each contact transmits microbes at rate *λ* in each direction, and transmitted microbes are drawn from the donor in proportion to the abundance of their species: species *s* moves from host *h* to host *h*′ at rate *λA*_*hh*′_ *N*_*s,h*_*/N*_*h*_. Transmission removes microbes from the donor and adds them to the recipient, without changing their species. Because the rate is set per contact, a host with *k* contacts senTransmission removes microbeds and receives microbes at a total rate *λk*: better-connected hosts exchange more microbes.

### Timescales and dimensionless parameters

We measure time in microbial lifetimes, 1*/d*. Two timescales are relevant. After a perturbation, the load of a host returns to *N*\* within a few lifetimes. Species composition changes much more slowly, through ecological drift: random divisions and deaths change the abundance of each species until it is lost from its host or takes over. We call drift time the timescale of these changes, *τ* = *N*\**/d*. It is the mean time a newly arrived microbe needs to take over its host, conditional on doing so; under neutrality, a single arrival takes over with probability only 1*/N*\*.

The species composition of a host results from a balance between drift, which removes species, and the arrival of microbes from the environment and from other hosts, which brings species in. To compare these processes, we express arrival rates relative to drift. During one drift time, a host receives *cN*\**/d* immigrants, of which on average *c/d* would take over. We therefore define

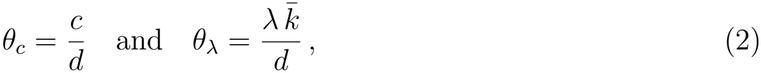

the numbers of immigrants and of transmitted microbes that would take over a host per drift time, where 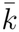 is the mean number of contacts per host. Equivalently, they count arrivals per host per microbial lifetime, from the environment and from other hosts respectively. We refer to *θ*_*c*_ as immigration relative to drift and to *θ*_*λ*_ as transmission relative to drift. Because hosts differ in their number of contacts, *θ*_*λ*_ describes transmission for the average host: a host with *k* contacts receives *λk/d* transmitted microbes per lifetime.

These two parameters do not describe diversity on their own. Diversity also depends on the number of species in the environmental pool, *S*, on the number of hosts, *H*, and on the structure of the network. Moreover, immigrants and transmitted microbes differ in what they bring: immigrants are drawn from the environmental pool, whereas transmitted microbes reflect the composition of other hosts. The aim of *θ*_*c*_ and *θ*_*λ*_ is to express the rates of the model on a common scale, because what matters is not *c, λ* or *N*\* separately, but how often microbes arrive compared with how fast drift removes them. For the inverse Simpson index (see below), this statement is exact: once *S, H* and the network are fixed, within-host, between-host and population diversity depend on the rates of the model only through *θ*_*c*_ and *θ*_*λ*_, and not on *N*\* (Supplementary Information, Section I). Parameter values are given in Table 1.

**Table 1:** Model parameters.

| Symbol | Meaning | Value |
|---|---|---|
| *d* | per-microbe death rate; sets the time unit | 1 |
| *b* | per-microbe division rate at low density | 2 |
| *N*<sup>\*</sup> | equilibrium load per host, *K*(1 − *d*/*b*) | 200 (complete), 100 (other networks) |
| *K* | carrying capacity per host | 2*N*<sup>\*</sup> |
| *S* | species in the environmental pool | 25 |
| *H* | number of hosts | 10 (complete), 50 (other networks) |
| *θ*<sub>*c*</sub> | immigration relative to drift, *c*/*d* | 10<sup>−2</sup> to 10<sup>2</sup> |
| *θ*<sub>*λ*</sub> | transmission relative to drift, *λ* *k̄*/*d* | 10<sup>−2</sup> to 10<sup>2</sup> |

### Host networks

We use three families of social contact networks, each isolating one structural feature.

- **Complete network**. Every host is in contact with every other host. With no structure to distinguish hosts, it isolates the balance between immigration and transmission.
- **Barabási–Albert networks**. Built by preferential attachment [18]: starting from three fully connected hosts, each new host connects to two existing hosts chosen with probability proportional to their number of contacts. With *H* = 50, the mean number of contacts is about 4 and ranges from 2 to about 15, as in many animal social networks in which a few individuals are much more connected than most. These networks isolate the effect of a host’s number of contacts.
- **Clustered networks**. *H* = 50 hosts in 5 clusters of 10. Every host is in contact with all 9 other hosts of its cluster and with 1 host of another cluster, so that all hosts have the same number of contacts. These networks isolate the effect of cluster membership.

All networks are undirected and connected. Results on Barabási–Albert and clustered networks are averaged across 20 independent network realizations.

To compare networks, we keep *θ*_*λ*_ fixed by setting the per-contact rate to 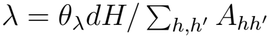, so that networks differ only in how transmission is distributed among hosts, not in its total amount.

### Stochastic simulations

The model is a continuous-time Markov process, simulated exactly with the Gillespie algorithm [19]. All simulations start from the same even state, in which every species has ⌊*N*\**/S*⌋ microbes in every host. Because this state is artificial, we first let each simulation run long enough for the species composition to lose the memory of its initial state, and only then record 20 snapshots of **N**, spaced so that they are approximately independent. The required duration, which ranges from a fraction of a drift time to many drift times depending on immigration and transmission, is computed from our analytical predictions (Supplementary Information, Section II.2). Each parameter set is simulated with 8 independent replicates on the complete network, and once on each of the 20 realizations of the networks.

### Diversity measures

Diversity can be measured in several ways, which differ in how much weight they give to rare species. Richness counts every species present, however rare; the Shannon index weights species by their abundance; and the Simpson index is dominated by the most abundant species. Hill numbers express these indices on a common scale, as an effective number of species: the number of equally abundant species that would give the same value of the index [20, 21]. In the main text, we report the inverse Simpson index, 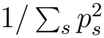, where *p*_*s*_ is the relative abundance of species *s*, because it reflects the species that make up most of a host’s microbiota and because our analytical predictions are most accurate for it. Results for richness and the exponential of Shannon entropy are shown in Figures S1–S3.

We measure diversity at three levels. Within-host diversity *α* is the effective number of species in a typical host; population diversity *γ* is the effective number of species when all hosts are pooled; and between-host diversity *β* = *γ/α* is the effective number of distinct host communities, ranging from 1 when all hosts are identical to *H* when no two hosts share a species. To compare individual hosts, we apply the same definitions to a pair of hosts, which gives a *β* between 1 (identical hosts) and 2 (no shared species), and to a host paired with the pooled community of all other hosts of its network. Diversities are computed in each snapshot and averaged over snapshots. On the complete network, error bars are standard errors across 8 independent simulations, and reflect stochastic variation only. On random networks, each of the 20 network realizations is simulated once, so that error bars also include differences between networks: they are standard errors across network realizations for the clustered networks, and across hosts with the same number of contacts, pooled over realizations, for the Barabási–Albert networks.

### Analytical predictions

We complement simulations with analytical predictions, derived in the Supplementary Information. Their common principle is to pick two microbes and follow their ancestry back in time. Going back, either their ancestral lineages merge into a common ancestor within a host, in which case the two microbes belong to the same species, or one of the lineages first traces back to an immigrant from the environment. In the latter case, the two microbes can still belong to the same species by chance, with probability 1*/S*, because the environmental pool contains only *S* species. The probability that two microbes belong to the same species, which determines the inverse Simpson index, therefore follows from comparing the rates at which lineages merge, trace back to immigrants and move between hosts through transmission. Without transmission, each host is a classical neutral local community [22, 23], whose stationary composition is known exactly. On the complete network with transmission, the inverse Simpson index can still be computed exactly. On structured networks, we use two approximations: hosts with the same number of contacts are treated as equivalent for the degree effect, and hosts of the same cluster are treated as equivalent for the cluster effect.

## Results

### Immigration enriches hosts, whereas transmission homogenizes them

We first consider a population in which every host is in contact with every other host, so that no host occupies a particular position (Figure 2).

**Figure 2:**
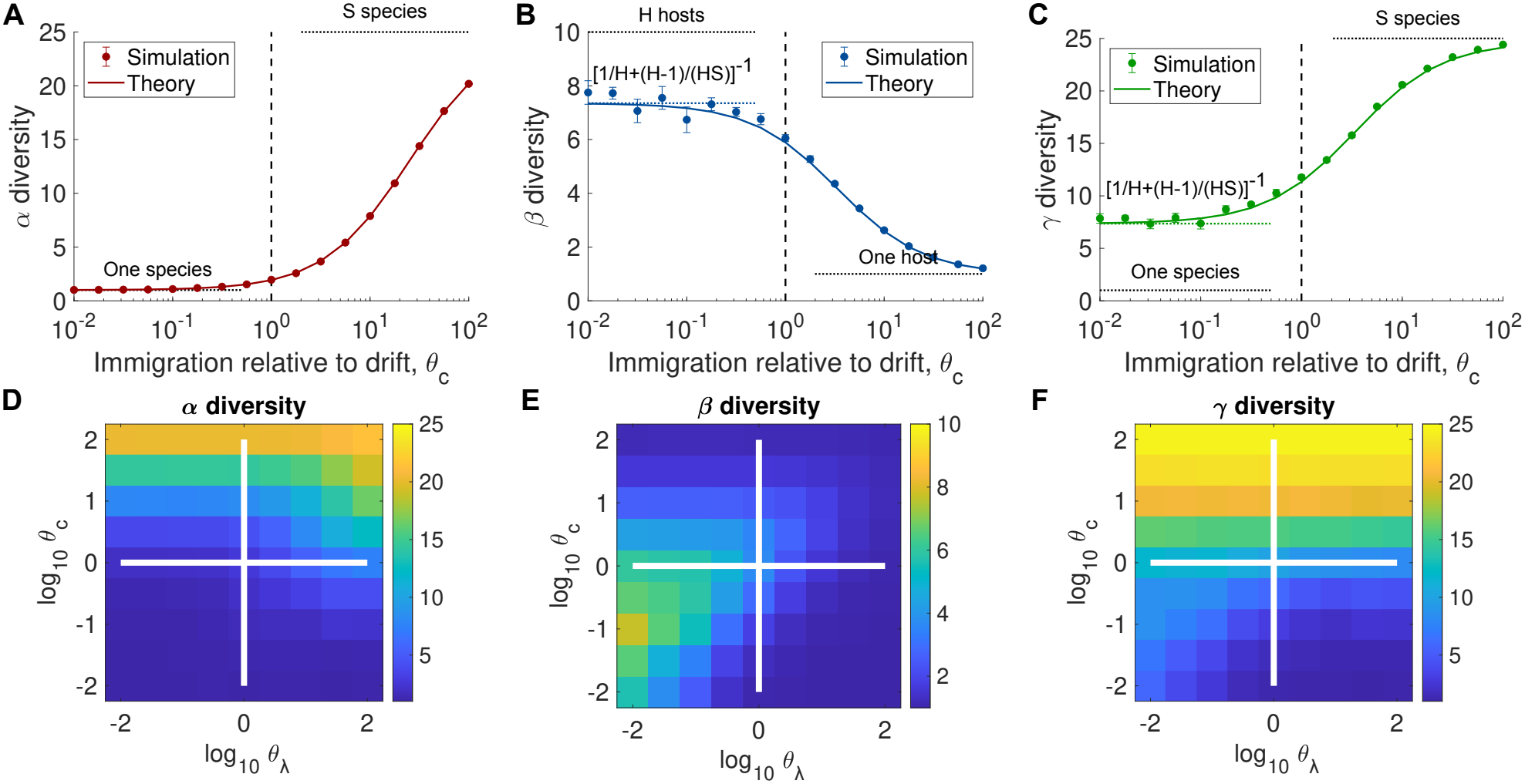
Immigration enriches hosts, whereas transmission homogenizes them. Diversity in the complete network of *H* = 10 hosts. **(A–C)** Without transmission, within-host (*α*, A), between-host (*β*, B) and population (*γ*, C) diversity (inverse Simpson index) against immigration relative to drift, *θ*_*c*_. Points: simulated data (mean ± standard error over 8 replicates); lines: analytical predictions (Eq. 3). Vertical dashed line: *θ*_*c*_ = 1; dotted black lines: limiting values at low and high immigration; dotted colored line: low-immigration limit of *β* and *γ* (Eq. 4). **(D–F)** Inverse Simpson index of *α* (D), *β* (E) and *γ* (F) diversity against transmission relative to drift, *θ*_*λ*_, and immigration relative to drift, *θ*_*c*_. White lines mark *θ*_*λ*_ = 1 and *θ*_*c*_ = 1.

Alt text: Six panels showing diversity in a population of ten hosts that are all in contact. The top three panels show, without transmission, within-host, between-host and population diversity against immigration on a logarithmic scale, with simulated points closely following analytical curves. Within-host diversity rises from one species at low immigration to the pool size at high immigration; between-host diversity falls from about 7.4 to one; population diversity rises from about 7.4 to the pool size. The bottom three panels are heatmaps of the same three quantities against transmission and immigration: within-host diversity increases with immigration and, at intermediate immigration, with transmission; between-host diversity is high only when both immigration and transmission are low; population diversity depends mainly on immigration.

#### Without transmission, environmental immigration alone sets diversity

When hosts do not exchange microbes, each host is an independent local community fed by the environment, and diversity at every level is controlled by immigration relative to drift alone (Figure 2A–C). Following two microbes back in time gives within-host and population diversity in closed form (Supplementary Information, Section I.1):

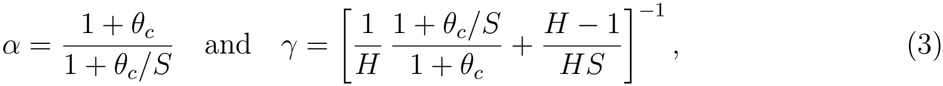

and between-host diversity follows as *β* = *γ/α*. These expressions match the simulations over the whole range of immigration (Figure 2A–C). The transition between two regimes occurs around *θ*_*c*_ ≈ 1, that is, when successful immigrants arrive about as often as a single immigrant takes over its host. When immigration is rare (i.e., *θ*_*c*_ ≪ 1), drift drives each host to be dominated by a single species before a new species can establish, so that *α* ≈ 1. Hosts nevertheless differ from one another, because each is dominated by a species drawn at random from the environment. Between-host and population diversity then approach the limit of Eq. (3),

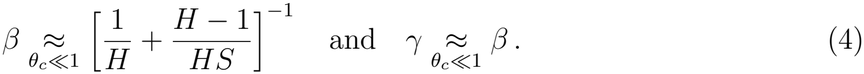

Two microbes drawn from the host population come from the same host with probability 1*/H*, in which case they belong to the same species, and otherwise from two hosts dominated by the same species with probability 1*/S*. With *H* = 10 hosts and *S* = 25 species, this gives about 7.4: fewer than *H*, because some hosts are dominated by the same species by chance. When immigration is frequent (i.e., *θ*_*c*_ ≫1), every host samples the environmental pool faster than drift removes species, so that each host resembles the pool: *α* and *γ* approach *S*, and *β* approaches 1.

#### Transmission acts as additional immigration, but makes hosts alike

Adding transmission does not change the dominant role of immigration, which still sets the overall level of diversity (Figure 2D–F). Transmission increases within-host diversity, because each host receives the species that other hosts have acquired from the environment (Figure 2D). Our analytical results make this intuition quantitative: for abundant species, a host of the complete network behaves exactly like an isolated host receiving immigration

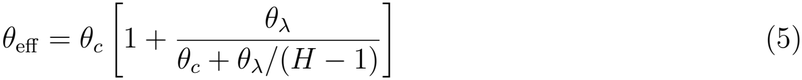

from the environment (Supplementary Information, Section I.2), so that within-host diversity is given by Eq. (3) with *θ*_*c*_ replaced by *θ*_eff_. When transmission is weak compared with immigration, *θ*_eff_ ≈ *θ*_*c*_ + *θ*_*λ*_: transmitted microbes are as “new” to a host as immigrants, because other hosts are essentially unrelated to it. When transmission is strong, *θ*_eff_ saturates at *Hθ*_*c*_: the hosts merge into a single community that receives *H* times the immigration of one host. Transmission can therefore enrich hosts only with species that the host population as a whole has acquired from the environment. This explains why its effect on within-host diversity is strongest at intermediate immigration (1 ≲ *θ*_*c*_ ≲ 10), and negligible at low immigration, where the whole population holds few species.

Conversely, transmission reduces between-host diversity (Figure 2E). At low immigration, hosts remain distinct as long as transmission is weaker than drift (*θ*_*λ*_ ≪ 1), and become alike once microbes move between hosts faster than drift can make them diverge (*θ*_*λ*_ ≳ 1). At high immigration, hosts already resemble the environmental pool, so that transmission has little to homogenize. Finally, population diversity is set almost entirely by immigration (Figure 2F): transmission redistributes species among hosts but does not introduce new ones. At low immigration, it even reduces population diversity, because hosts that exchange microbes faster than they drift behave as a single large community, which converges to a single dominant species instead of keeping different dominant species in different hosts.

These patterns hold for richness and Shannon diversity (Figure S1).

### Social network structure matters only under certain conditions of immigration and transmission

In the complete network, all hosts are equivalent. However, in real host populations, individuals may differ in their number of social contacts, and contacts are often grouped into clusters such as families or social groups. We now ask how these two features of social networks shape microbiota diversity, keeping the total amount of transmission fixed.

#### Well-connected hosts carry more diverse microbiota

We first used networks in which a few hosts have many more contacts than most, as generated by preferential attachment. Well-connected hosts carry more diverse microbiota than poorly connected hosts, but only for some combinations of immigration and transmission (Figure 3A). When transmission is weak compared with drift (*θ*_*c*_ = 1, *θ*_*λ*_ = 0.1), diversity barely depends on the number of contacts: every host is shaped by its own immigration and drift. When transmission is strong (*θ*_*c*_ = 1, *θ*_*λ*_ = 10), within-host diversity more than doubles between hosts with 2 contacts and the most connected hosts. At low immigration (*θ*_*c*_ = 0.1), less transmission is needed to produce a similar relative increase, whereas at high immigration (*θ*_*c*_ = 10), the increase is weaker relative to the baseline diversity, because every host already receives many species from the environment. In all four cases, our analytical predictions, which treat hosts with the same number of contacts as equivalent (Supplementary Information, Section I.3), capture how diversity changes with the number of contacts (Figure 3A).

**Figure 3:**
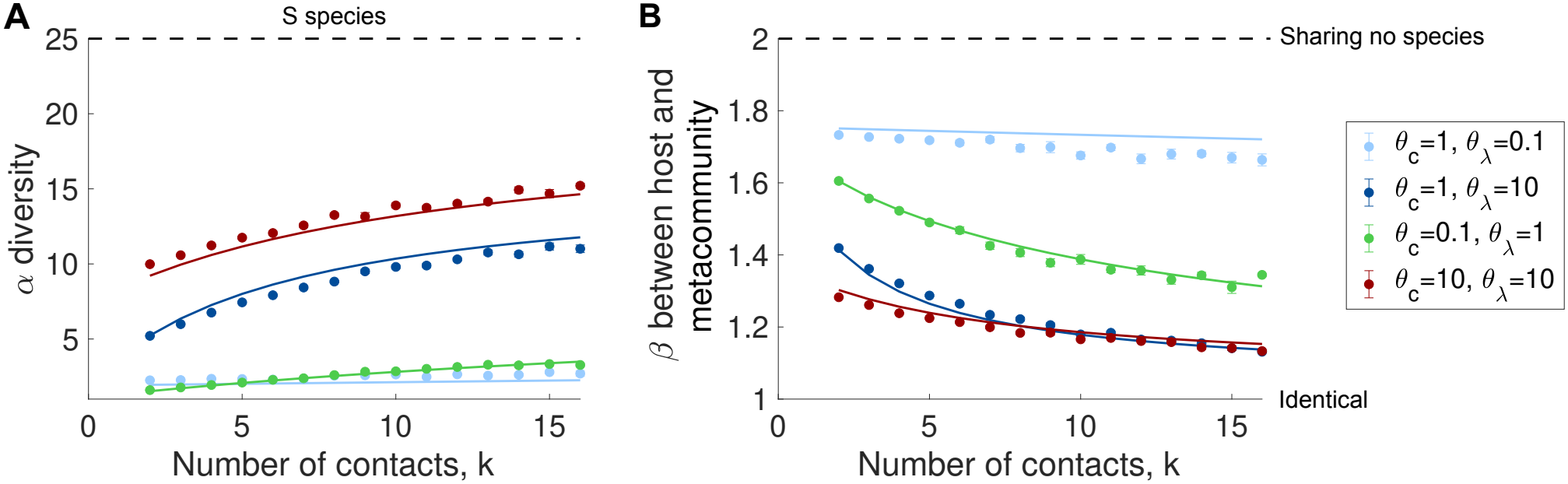
Well-connected hosts carry more diverse microbiota, only under certain conditions of immigration and transmission. Barabási–Albert networks of *H* = 50 hosts. **(A)** Within-host diversity (inverse Simpson index) against the number of contacts of a host, *k*, for four combinations of immigration (*θ*_*c*_) and transmission (*θ*_*λ*_) relative to drift. Colours indicate immigration (green: *θ*_*c*_ = 0.1; blue: *θ*_*c*_ = 1; red: *θ*_*c*_ = 10), and shades indicate transmission (light: *θ*_*λ*_ = 0.1; medium: *θ*_*λ*_ = 1; dark: *θ*_*λ*_ = 10). Points: simulations, pooled over hosts with the same number of contacts across 20 network realizations (mean ± standard error across hosts with the same number of contacts); lines: analytical predictions from a degree-based approximation (Supplementary Information, Section I.3; Eqs. S13–S15 for A and Eq. S19 for B). **(B)** Between-host diversity between a host and the pooled community of all other hosts of its network, against *k*. Alt text: Two panels showing diversity against the number of social contacts of a host in preferential-attachment networks, for four combinations of immigration and transmission, with simulated points and analytical curves. In the left panel, within-host diversity is nearly constant when transmission is weak, roughly doubles from the least to the most connected hosts when transmission is strong, and increases more modestly at high immigration. In the right panel, between-host diversity between a host and the rest of its network decreases with the number of contacts, except when transmission is weak, showing that well-connected hosts are closer to the population average.

A simple argument explains these conditions. As in the complete network, transmission acts as additional immigration, and a host with *k* contacts behaves approximately like an isolated host with immigration 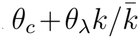 (Supplementary Information, Section I.3). Contacts therefore matter when transmission is comparable to or stronger than immigration, but stop mattering once a host’s total input saturates the diversity available in the environment. The effect of the number of contacts is largest when transmission per host is close to

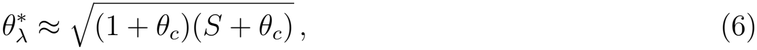

which increases with immigration and with the diversity of the environmental pool. The degree effect is weaker for richness than for the inverse Simpson index (Figure S2): rare species arrive from the environment at the same rate in every host, whatever its number of contacts, whereas transmission mainly spreads the dominant species of neighbouring hosts.

Well-connected hosts are also closer to the average composition of the host population (Figure 3B). Between-host diversity between a host and the rest of its network decreases with the number of contacts, because hubs sample microbes from a larger fraction of the population. This pattern, which arises here from neutral transmission alone, matches the observation that socially central individuals are microbially closest to their village [8].

#### Hosts of the same social cluster share more species

We then used networks in which hosts are grouped into clusters, with all hosts having the same number of contacts, and compared pairs of hosts in the same cluster with pairs in different clusters (Figure 4). Hosts of the same cluster are more alike than hosts of different clusters, but again only under certain conditions. At low immigration (*θ*_*c*_ = 0.1, Figure 4A), the difference between pairs in the same cluster and pairs in different clusters is largest at intermediate transmission: at *θ*_*λ*_ = 1, between-host diversity is about 1.5 for pairs in the same cluster and 1.8 for pairs in different clusters. At intermediate immigration (*θ*_*c*_ = 1, Figure 4B), hosts of the same cluster are also more alike than hosts of different clusters, but the difference only becomes clear at stronger transmission (*θ*_*λ*_ = 10). At high immigration (*θ*_*c*_ = 10, Figure 4C), the difference almost vanishes. The difference disappears in three limits. When transmission is weak, all hosts are shaped independently by drift and immigration, whatever their cluster. When transmission is strong, the few contacts between clusters suffice to homogenize the whole population. When immigration is strong, immigration from the shared environment erases the identity of clusters. The cluster effect thus results from a competition between three rates. Transmission within clusters homogenizes cluster members, whereas transmission between clusters and immigration from the shared environment homogenize the whole population. Clusters acquire a distinct composition when transmission within clusters is faster than drift, while both transmission between clusters and immigration remain slow. Our analytical predictions, which treat the hosts of a cluster as equivalent (Supplementary Information, Section I.4), capture these trends (Figure 4).

**Figure 4:**
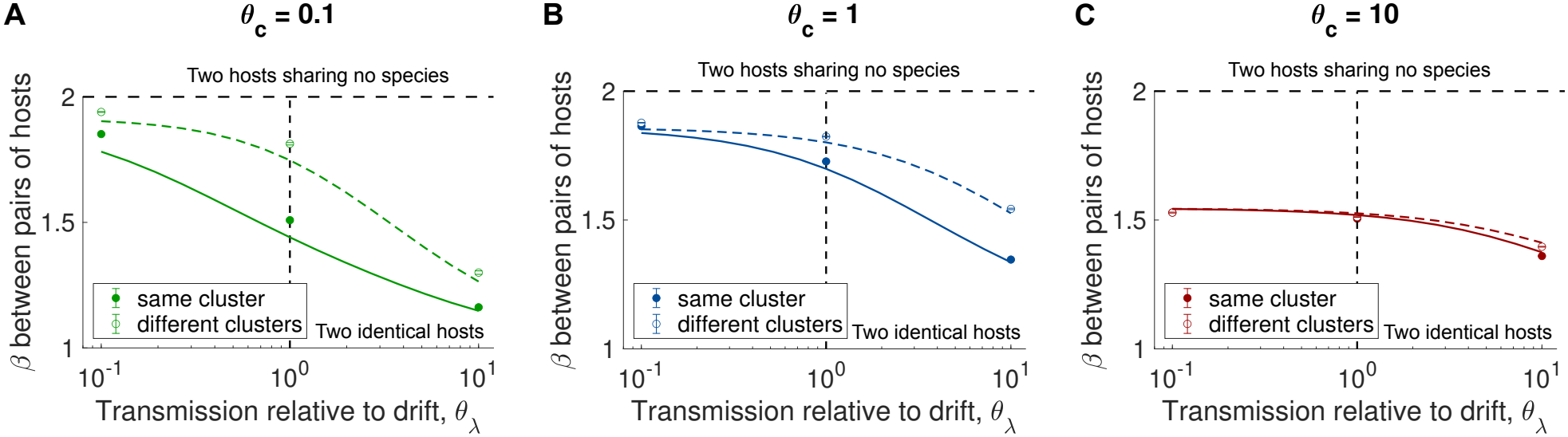
Hosts of the same social cluster share more species, mostly at low immigration and intermediate transmission. Clustered networks of 5 clusters of 10 hosts. Between-host diversity (inverse Simpson index) between pairs of hosts in the same cluster (filled circles, solid lines) and in different clusters (open circles, dashed lines), against transmission relative to drift, *θ*_*λ*_, at low **(A)**, intermediate **(B)** and high **(C)** immigration relative to drift, *θ*_*c*_. A value of 1 means identical hosts, and 2 hosts sharing no species. Points: simulations (mean ± standard error over 20 network realizations); lines: analytical predictions from a model in which the hosts of a cluster are equivalent (Supplementary Information, Section I.4; Eqs. S20–S23). Vertical dashed line: *θ*_*λ*_ = 1. Alt text: Three panels showing between-host diversity for pairs of hosts against transmission, at low, intermediate and high immigration, in networks of five clusters of ten hosts. Each panel compares pairs of hosts in the same cluster, shown as filled points and solid curves, with pairs in different clusters, shown as open points and dashed curves. At low and intermediate immigration, pairs in the same cluster are more similar than pairs in different clusters, with the largest difference at intermediate to strong transmission. At high immigration, the two curves almost coincide. Simulated points follow the analytical curves.

These patterns hold for richness and Shannon diversity (Figure S3).

## Discussion

Whether and how social contacts shape host microbiota has become a central question in microbial ecology, but empirical studies have yielded contrasting answers. Using a neutral model of microbiota assembly, we showed that the signature of social transmission depends on how transmission compares with two other processes: ecological drift within hosts and immigration from the environment. In a population in which all hosts are in contact, environmental immigration sets the overall level of diversity, whereas transmission enriches individual hosts but makes them alike. In structured networks, well-connected hosts carry more diverse microbiota and hosts of the same cluster share more species, but only when transmission is strong enough compared with drift, and immigration is weak enough not to erase host-specific signatures.

### Conditions for social signatures

The dependence on immigration and transmission offers a simple explanation for the mixed empirical evidence. In our model, the same transmission process leaves a strong signature in some conditions and none in others, and the signature can be lost in three ways. First, when hosts acquire most of their microbes from a shared environment, the social network and microbiota are only weakly associated, even if social transmission occurs. Second, when transmission is weak compared with drift, each host’s microbiota is shaped mainly by its own environmental exposure and drift. Third, when transmission is strong within social groups, group members become alike, which erases the signature of finer social relationships while preserving differences between groups. This last case may explain why, in wild primates, social group but not social relationships within groups predicted microbiota composition [9], whereas social relationships predicted microbiota in other populations [2, 5]. More generally, contrasting results between studies [5, 10] may reflect differences in environmental exposure and in the intensity of social transmission, rather than the presence or absence of transmission.

### Testable predictions

Our results suggest four predictions that could be tested with data. First, social signatures should weaken as environmental exposure increases, for example across seasons, habitats or diets that differ in microbial exposure. Second, social effects should be more detectable for dominant species, as captured by the inverse Simpson index, than for richness, because rare species arrive from the environment in all hosts regardless of their social position. Third, in populations where social transmission is strong compared with environmental acquisition, well-connected individuals should carry more diverse microbiota and be closer to the population average, in line with observations in humans [8]; in populations with high environmental exposure, the number of social contacts should matter little. Fourth, under the same conditions, members of a social cluster should share more species than members of different clusters, unless transmission within clusters is so strong that it homogenizes the whole population. Because our model is neutral, deviations from these predictions would also be informative, pointing to selection by hosts or interactions between microbes.

### Relation to previous theory

Our results connect to neutral metacommunity theory, in which local communities are linked by dispersal. In these models, new species arise by speciation, modeled as each newborn individual having a small probability of belonging to a new species. Because this probability does not depend on the species already present, speciation brings individuals unrelated to the residents at a constant rate, and plays the same role as immigration from an infinitely diverse species pool in our model. On networks of local communities, these models showed that local diversity increases with the centrality of a community, with the relevant scale of centrality depending on dispersal and speciation rates [16, 17], and the approach we use to derive analytical predictions was developed in this context. The degree effect we report is the microbiota counterpart of this result. These studies, however, did not distinguish acquisition from the environment and from other communities, nor did they consider similarity between communities, which are central to the question of social transmission. Neutral models of microbiomes have also shown that host population structure increases differences between host subpopulations [15]. Our work extends these approaches by focusing on social contact networks, by distinguishing environmental from social acquisition, and by providing analytical predictions that identify which combinations of immigration and transmission allow social structure to shape microbiota diversity.

### Limitations and extensions

Our model makes several simplifying assumptions. First, it is neutral: microbial species do not differ in their ability to colonize hosts, and hosts do not select their microbes. Neutral models nevertheless explain a part of the variation in some host-associated communities [13, 14], and provide the baseline against which non-neutral processes can be detected. In particular, species probably differ in how easily they are transmitted between hosts, for example depending on their ability to survive outside a host. Our results suggest that the social signature should then differ between species: species that are readily transmitted should follow the social network more closely than species acquired mainly from the environment. Second, the environmental pool is independent of the hosts. Indirect transmission between hosts that share space, for example through contact with feces, is covered by our model as transmission along contacts. In many systems, however, hosts also shed microbes into an environment shared by the whole population, which then acts as a delayed route of transmission between all hosts and blurs the distinction between environmental and social acquisition. Third, networks are static and hosts are immortal, whereas host turnover and inheritance of microbes from parents add further routes of acquisition and timescales [24]. Relaxing these assumptions, in particular by including differences in transmissibility between species, host turnover and environmental reservoirs fed by hosts, are natural next steps.

### Conclusion

Social transmission does not leave a signature in host microbiota under all conditions. Its effects on within-host diversity, on similarity between hosts and on the role of network position all depend on how transmission compares with ecological drift and environmental immigration. Accounting for this balance should help interpret the contrasting results of empirical studies and design studies able to detect social effects.

## Data availability

The code used for simulations and analytical predictions is available at https://github.com/LcMrc/social_tra and will be deposited on Zenodo upon acceptance of the paper.

## Author Contributions

- **Conceptualization:** Loïc Marrec
- **Formal Analysis:** Loïc Marrec
- **Funding Acquisition:** Sonja Lehtinen
- **Investigation:** Loïc Marrec
- **Methodology:** Loïc Marrec
- **Software:** Loïc Marrec
- **Supervision:** Sonja Lehtinen
- **Visualization:** Loïc Marrec
- **Writing – Original Draft Preparation:** Loïc Marrec
- **Writing – Review & Editing:** Loïc Marrec, Sonja Lehtinen

## Acknowledgments

The authors thank the EE Group at Unil for insightful discussions.

