## Supplementary Information for "When and how does social transmission shape host microbiota diversity?"


#### Contents



- **I Analytical predictions** **2**
  - I.1 Without transmission 3
    - I.1.1 $\alpha$ diversity 3
    - I.1.2 $\gamma$ diversity 3
    - I.1.3 $\beta$ diversity 3
  - I.2 With transmission: complete network 3
    - I.2.1 $\alpha$ diversity 4
    - I.2.2 $\gamma$ diversity 4
    - I.2.3 $\beta$ diversity 4
  - I.3 With transmission: number of contacts 4
    - I.3.1 $\alpha$ diversity 5
    - I.3.2 $\beta$ diversity 6
  - I.4 With transmission: clusters 6
    - I.4.1 $\beta$ diversity between pairs of hosts 7
  - I.5 Range of validity 7
- **II Simulation details** **8**
  - II.1 Event selection 8
  - II.2 Burn-in and sampling 8
  - II.3 Networks 8
  - II.4 Diversity estimators 9
- **III Supplementary figures** **9**

### I Analytical predictions

This section derives analytical predictions for the inverse Simpson index ($q = 2$) of within-host ($\alpha_2$), population ($\gamma_2$) and between-host ($\beta_2$) diversity. We first introduce the approximations and the method used throughout, then treat the model without transmission (Section I.1), with transmission on the complete network (Section I.2), the effect of the number of contacts (Section I.3) and the effect of clusters (Section I.4). Section I.5 discusses the range of validity of the predictions. Simulated results for richness ($q = 0$) and the exponential of Shannon entropy ($q = 1$) are shown in Section III.

#### Preliminaries

**Fixed-size hosts.** In the model, the microbial load $N_h$ of each host fluctuates around $N^* = K(1 - d/b)$, and these fluctuations relax within a few microbial lifetimes, much faster than species composition changes (main text). We therefore approximate each host as a community of exactly $N \equiv N^*$ microbes, in which births balance deaths, each occurring at rate $dN$. Section I.5 quantifies the error made by this approximation.

**The inverse Simpson index as a probability.** For a community with relative abundances $p_s$, $\sum_s p_s^2$ is the probability that two microbes drawn at random belong to the same species, and the inverse Simpson index is its inverse. We call identity probability, and denote $F$, the probability that two *distinct* microbes belong to the same species. It differs from $\sum_s p_s^2$ only by terms of order $1/N$, which we neglect. With hosts weighted equally (Jost, 2007), within-host diversity is $\alpha_2 = \left(\frac{1}{H} \sum_h \sum_s p_{s,h}^2\right)^{-1}$. When hosts are statistically equivalent, the average over hosts approaches its expectation, and

$$\alpha_2 = \frac{1}{F_s}\,, \tag{S1}$$

where $F_s$ is the identity probability of two microbes from the same host. Population diversity $\gamma_2$ follows in the same way from the pooled composition, and $\beta_2 = \gamma_2/\alpha_2$.

**Two lineages backward in time.** To compute identity probabilities, we pick two distinct microbes and follow their ancestry backward in time. Going back, one of three things eventually happens first: the two ancestral lineages merge into a common ancestor (they *coalesce*), one of them turns out to descend from an immigrant, or one of them turns out to have been transmitted from another host. If the lineages coalesce before either reaches the environmental pool, the two microbes belong to the same species. If one lineage reaches the pool first, its species is an independent draw from the pool, and the two microbes match with probability $1/S$. Denoting by $G$ the probability of coalescing before reaching the pool,

$$F = G + \frac{1 - G}{S}\,. \tag{S2}$$

**Backward rates.** In a host of size $N$ at equilibrium, births occur at rate $dN$, and each birth creates one parent–offspring pair among the $N(N-1)/2$ pairs of microbes. Two lineages in the same host therefore coalesce at rate $dN \times 2/[N(N-1)] \simeq 2d/N$. A lineage traces back to an immigrant at rate $c/N$, since a fraction $c/(dN)$ of all arrivals are immigrants. Finally, a lineage in host $h$ traces back to a transmission from host $j$ at rate $\lambda A_{jh}/N$. All rates share the factor $1/N$, so we measure time backward in units of $N/d$. In these units, two lineages in the same host coalesce at rate 2, each lineage reaches the pool at rate $\theta_c$, and each lineage jumps to a given neighbouring host at rate

$$\Lambda = \frac{\lambda}{d}\,. \tag{S3}$$

The common factor $1/N$ cancels from all comparisons between rates. This is why the inverse Simpson index depends on the dimensionless parameters $\theta_c$ and $\theta_\lambda$, but not on the size $N$ of hosts.

#### I.1 Without transmission

##### I.1.1 $\alpha$ diversity

Without transmission, two lineages in the same host either coalesce (rate 2) or one of them reaches the pool (rate $2\theta_c$). The probability that they coalesce first is $G_s = 1/(1 + \theta_c)$, so that, by Eqs. (S1) and (S2),

$$\alpha_2 = \frac{1 + \theta_c}{1 + \theta_c/S}\,. \tag{S4}$$

This expression coincides with the inverse Simpson index of the stationary composition of a neutral local community fed by immigration (Hubbell, 2001; Etienne, 2005). When immigration is rare ($\theta_c \to 0$), each host is dominated by a single species and $\alpha_2 \to 1$. When immigration is frequent ($\theta_c \to \infty$), each host samples the pool faster than drift removes species, and $\alpha_2 \to S$.

##### I.1.2 $\gamma$ diversity

Two microbes drawn from the pooled population come from the same host with probability $1/H$, in which case they are identical with probability $F_s$, and from two different hosts otherwise. Without transmission, lineages in different hosts can never coalesce, so that $G_d = 0$ and $F_d = 1/S$. Hence

$$\gamma_2 = \left[\frac{F_s}{H} + \frac{H-1}{H}\,\frac{1}{S}\right]^{-1}, \qquad F_s = \frac{1 + \theta_c/S}{1 + \theta_c}\,. \tag{S5}$$

When $\theta_c \to 0$, each host is dominated by one species drawn uniformly from the pool, $F_s \to 1$ and

$$\gamma_2 \to \left[\frac{1}{H} + \frac{H-1}{HS}\right]^{-1}, \tag{S6}$$

that is, about 7.4 with $H = 10$ hosts and $S = 25$ species: fewer than $H$, because some hosts are dominated by the same species by chance. When $\theta_c \to \infty$, $\gamma_2 \to S$.

##### I.1.3 $\beta$ diversity

Between-host diversity follows from $\beta_2 = \gamma_2/\alpha_2$. When $\theta_c \to 0$, $\alpha_2 \to 1$ and $\beta_2 \to \gamma_2$, given by Eq. (S6). When $\theta_c \to \infty$, all hosts resemble the pool and $\beta_2 \to 1$.

#### I.2 With transmission: complete network

##### First-step equations

On the complete network, every host has $H - 1$ contacts and $\theta_\lambda = \Lambda(H - 1)$. All pairs of hosts are equivalent, so only two probabilities are needed: $G_s$ for two lineages in the same host, and $G_d$ for two lineages in different hosts. We condition on the first event, going back in time.

*Same host.* The total rate of events is $2 + 2\theta_c + 2\theta_\lambda$. Coalescence (rate 2) gives identity; immigration of either lineage (rate $2\theta_c$) ends the race without coalescence; a transmission (rate $2\theta_\lambda$) moves one lineage to another host. Hence

$$(1 + \theta_c + \theta_\lambda)\,G_s = 1 + \theta_\lambda\,G_d\,. \tag{S7}$$

*Different hosts.* The lineages cannot coalesce. Each reaches the pool at rate $\theta_c$, and each jumps at rate $\Lambda$ to any one of the $H-1$ other hosts: into the host of the other lineage (total rate $2\Lambda$), which gives a same-host pair, or into one of the $H-2$ remaining hosts, which leaves the lineages in different hosts:

$$(\theta_c + \theta_\lambda)\, G_d = \Lambda\, G_s + \Lambda(H-2)\, G_d \quad \Longleftrightarrow \quad (\theta_c + \Lambda)\, G_d = \Lambda\, G_s\,. \tag{S8}$$

##### I.2.1 $\alpha$ diversity

Substituting $G_d = \Lambda G_s/(\theta_c + \Lambda)$ into Eq. (S7) gives $G_s = 1/(1 + \theta_{\text{eff}})$, with the effective immigration

$$\theta_{\text{eff}} = \theta_c \left[ 1 + \frac{\theta_\lambda}{\theta_c + \theta_\lambda/(H-1)} \right]\,, \tag{S9}$$

and therefore

$$\alpha_2 = \frac{1 + \theta_{\text{eff}}}{1 + \theta_{\text{eff}}/S}\,. \tag{S10}$$

This is Eq. (S4) with $\theta_c$ replaced by $\theta_{\text{eff}}$: a host of the complete network behaves exactly like an isolated host receiving immigration $\theta_{\text{eff}}$. Equation (S9) identifies two regimes. When $\theta_\lambda \ll (H-1)\,\theta_c$, $\theta_{\text{eff}} \simeq \theta_c + \theta_\lambda$: transmitted microbes are as “new” as immigrants, because the other hosts are essentially unrelated to the focal host. When $\theta_\lambda \gg (H-1)\,\theta_c$, $\theta_{\text{eff}} \to H\theta_c$: the hosts merge into a single community receiving $H$ times the immigration of one host. Transmission can therefore at most multiply the effective immigration by $H$, which explains why it increases within-host diversity mostly at intermediate immigration.

##### I.2.2 $\gamma$ diversity

The argument leading to Eq. (S5) still holds, with the identity probability of microbes from different hosts now given by Eq. (S8):

$$\gamma_2 = \left[ \frac{F_s}{H} + \frac{H-1}{H}\, F_d \right]^{-1}\,, \qquad F_d = G_d + \frac{1 - G_d}{S}\,, \quad G_d = \frac{\Lambda\, G_s}{\theta_c + \Lambda}\,. \tag{S11}$$

##### I.2.3 $\beta$ diversity

Equations (S10) and (S11) give $\beta_2 = \gamma_2/\alpha_2$ in closed form. Transmission lowers $\beta_2$ through two effects: it increases $\alpha_2$ (Eq. S9) and it makes hosts alike ($F_d \to F_s$). At low immigration it also lowers $\gamma_2$: when hosts exchange microbes faster than they drift, the population behaves as one large community, which converges to a single dominant species instead of keeping different dominant species in different hosts.

#### I.3 With transmission: number of contacts

##### Identity equations on any network

The two-lineage argument of Section I.2 applies to any network. Let $G_{hh'}$ be the probability that two lineages, one in host $h$ and one in host $h'$, coalesce before reaching the pool, and $k_h$ the number of contacts of host $h$. Conditioning on the first event backward in time gives one linear equation per pair of hosts,

$$\left[ 2\theta_c + \Lambda(k_h + k_{h'}) + 2\delta_{hh'} \right] G_{hh'} = 2\delta_{hh'} + \Lambda \sum_j \left( A_{jh}\, G_{jh'} + A_{jh'}\, G_{hj} \right)\,, \tag{S12}$$

where $\delta_{hh'} = 1$ if $h = h'$ and 0 otherwise (Economo and Keitt, 2008). The left-hand side is the total rate of events (immigration of either lineage, jumps of either lineage, and coalescence if both lineages are in the same host); the right-hand side lists the events that do not end the race: coalescence, and jumps of one lineage to a neighbouring host. These $H^2$ equations can be solved numerically for any network. They are exact within the fixed-size approximation, but do not give closed forms.

##### Degree-based mean-field approximation

**Assumptions.** To obtain predictions as a function of the number of contacts $k$, we assume that all hosts with the same number of contacts are equivalent, and that the network has no degree correlations, so that a neighbour of any host has $k'$ contacts with probability $w_{k'} = k'P(k')/\bar{k}$, where $P(k)$ is the degree distribution. We further assume that two lineages in different hosts have the same probability $G_d$ of coalescing before reaching the pool, whatever the hosts. The per-contact rate is $\Lambda = \theta_\lambda/\bar{k}$.

**Same host.** For two lineages in a host with $k$ contacts, Eq. (S12) becomes

$$G_s(k) = \frac{1 + \Lambda k\, G_d}{1 + \theta_c + \Lambda k}\,. \tag{S13}$$

**Different hosts.** Averaging Eq. (S12) over pairs of distinct hosts, a lineage jumps into the host of the other lineage with probability $1/(H-1)$ per jump on average, and that host has $k'$ contacts with probability $w_{k'}$. This gives the balance equation

$$\theta_c\, G_d = \frac{\Lambda \bar{k}}{H-1} \left[ \sum_k w_k\, G_s(k) - G_d \right]\,, \tag{S14}$$

whose solution, using Eq. (S13), is

$$G_d = \frac{\kappa\, \mathcal{A}}{\theta_c + \kappa\,(1 - \mathcal{B})}\,, \qquad \kappa = \frac{\Lambda \bar{k}}{H-1}\,, \quad \mathcal{A} = \sum_k \frac{w_k}{1 + \theta_c + \Lambda k}\,, \quad \mathcal{B} = \sum_k \frac{w_k\, \Lambda k}{1 + \theta_c + \Lambda k}\,. \tag{S15}$$

On the complete network, all hosts have $H - 1$ contacts, and Eqs. (S13)–(S15) reduce exactly to Eqs. (S7)–(S8).

##### I.3.1 $\alpha$ diversity

Within-host diversity of a host with $k$ contacts is $\alpha_2(k) = 1/F_s(k)$, with $F_s(k) = G_s(k) + [1 - G_s(k)]/S$.

**Where the number of contacts matters most.** When the population is diverse, $G_d \ll 1$, and Eq. (S13) gives $G_s(k) \simeq 1/(1 + \theta_c + \Lambda k)$: a host with $k$ contacts behaves like an isolated host with effective immigration $\theta_c + \Lambda k$,

$$\alpha_2(k) \simeq \frac{1 + \theta_c + \Lambda k}{1 + (\theta_c + \Lambda k)/S}\,. \tag{S16}$$

The sensitivity of diversity to the number of contacts, $s = \mathrm{d} \ln \alpha_2 / \mathrm{d} \ln k$, is then

$$s = (S - 1)\, \frac{x}{(1 + \theta_c + x)(S + \theta_c + x)}\,, \qquad x = \Lambda k\,, \tag{S17}$$

which vanishes when transmission is weak ($x \to 0$) and when it is strong ($x \to \infty$). It is maximal for $x^* = \sqrt{(1+\theta_c)(S+\theta_c)}$, which, for a typical host ($k \simeq \bar{k}$), locates the strongest effect of the number of contacts at

$$\theta_\lambda^* \simeq \sqrt{(1+\theta_c)(S+\theta_c)}\,, \qquad s_{\max} = \frac{S-1}{\left(\sqrt{1+\theta_c}+\sqrt{S+\theta_c}\right)^2}\,. \tag{S18}$$

The optimal transmission increases with immigration and with the diversity of the pool: contacts increase diversity until the total input of a host saturates the diversity of the pool. Equation (S18) relies on $G_d \ll 1$ and therefore becomes inaccurate at low immigration, where the population holds few species.

##### I.3.2 $\beta$ diversity

We consider two-host partitions, in which $\beta_2$ ranges from 1 (identical hosts) to 2 (no shared species). For two equally weighted communities $X$ and $Y$, with identity probabilities $F_X$ and $F_Y$ within each and $F_{XY}$ between them, two microbes drawn from the pooled pair come from the same community with probability $1/2$, so that

$$\alpha_2 = \left[\frac{F_X+F_Y}{2}\right]^{-1}, \qquad \gamma_2 = \left[\frac{F_X+F_Y+2F_{XY}}{4}\right]^{-1}, \qquad \beta_2 = \frac{2\,(F_X+F_Y)}{F_X+F_Y+2F_{XY}}\,. \tag{S19}$$

**Hosts with the same number of contacts.** For two hosts with $k$ contacts, $F_X = F_Y = F_s(k)$ and $F_{XY} = F_d$, so that $\beta_2(k) = 2F_s(k)/[F_s(k)+F_d]$. Well-connected hosts are more diverse, so that $F_s(k)$ decreases with $k$ and well-connected hosts are more alike.

**Host and rest of the network.** For a host with $k$ contacts and the pooled community of the $H-1$ other hosts, $F_X = F_s(k)$ and $F_{XY} = F_d$. Two microbes drawn from the rest of the network come from the same host with probability $1/(H-1)$, so that $F_Y = \bar{F}_s/(H-1) + (H-2)F_d/(H-1)$, where $\bar{F}_s = \sum_k P(k)F_s(k)$. Equation (S19) then gives the between-host diversity of a host with $k$ contacts and the rest of its network. These pairwise predictions neglect correlations between neighbouring hosts beyond those captured by $G_d$.

#### I.4 With transmission: clusters

We consider networks of $n_c$ clusters of $n$ hosts, in which every host has $k_{\text{in}}$ contacts within its cluster and $k_{\text{out}}$ contacts outside, so that all hosts have the same number of contacts $k = k_{\text{in}}+k_{\text{out}}$ and the per-contact rate is $\Lambda = \theta_\lambda/k$.

##### Hierarchical island model

**Assumptions.** We treat all hosts of a cluster as equivalent, as if every host were in contact with every other host of its cluster with the same total rate $\Lambda k_{\text{in}}$, and as if the $k_{\text{out}}$ contacts outside led to hosts drawn uniformly from the other clusters. Because hosts are fully connected within clusters, this approximation only concerns the contacts between clusters. This is the network counterpart of the hierarchical island model of population genetics. Only three probabilities are then needed: two lineages coalesce before reaching the environmental pool with probability $G_s$ if they are in the same host, $G_w$ if they are in different hosts of the same cluster, and $G_b$ if they are in different clusters.

**First-step equations.** Following two lineages backward in time, with the rates introduced in the Preliminaries, and conditioning on the first event:

$$(1 + \theta_c + \Lambda k)\, G_s = 1 + \Lambda \Big( k_{\text{in}}\, G_w + k_{\text{out}}\, G_b \Big)\,, \tag{S20}$$

$$(\theta_c + \Lambda k)\, G_w = \Lambda k_{\text{in}}\, \frac{G_s + (n-2)\, G_w}{n-1} + \Lambda k_{\text{out}}\, G_b\,, \tag{S21}$$

$$(\theta_c + \Lambda k)\, G_b = \Lambda k_{\text{in}}\, G_b + \Lambda k_{\text{out}} \left[ \frac{G_s + (n-1)\, G_w}{n\,(n_c - 1)} + \frac{n_c - 2}{n_c - 1}\, G_b \right]\,. \tag{S22}$$

In Eq. (S20), two lineages in the same host coalesce (rate 1, after dividing all rates by 2), reach the pool (rate $\theta_c$) or are separated when one of them jumps to another host (rate $\Lambda k$). In Eq. (S21), a jump within the cluster brings one lineage into the host of the other with probability $1/(n-1)$, and otherwise leaves them in different hosts of the same cluster, whereas a jump outside separates them into different clusters. In Eq. (S22), jumps within a cluster leave the lineages in different clusters, whereas a jump outside brings one lineage into the cluster of the other with probability $1/(n_c-1)$, and into the host of the other with probability $1/n$ within that cluster. Equations (S20)–(S22) form a $3 \times 3$ linear system, solved in closed form, and the identity probabilities $F_s$, $F_w$ and $F_b$ follow from Eq. (S2).

##### I.4.1 $\beta$ diversity between pairs of hosts

Applying Eq. (S19) to two hosts, with $F_X = F_Y = F_s$ and $F_{XY} = F_w$ or $F_b$,

$$\beta_2^{\text{same}} = \frac{2F_s}{F_s + F_w}\,, \qquad \beta_2^{\text{different}} = \frac{2F_s}{F_s + F_b}\,. \tag{S23}$$

Hosts of the same cluster are more alike than hosts of different clusters when $F_w > F_b$. This requires transmission within clusters to be fast enough compared with drift, while transmission between clusters and immigration remain slow. When $\Lambda \to 0$, $G_w = G_b = 0$; when $\Lambda \to \infty$, $G_w = G_b$; and when $\theta_c$ is large, all $G$ vanish. In all three limits, the cluster effect disappears, which explains why the cluster effect appears only under certain conditions.

#### I.5 Range of validity

**Fluctuating loads.** In the full model, immigrants are added to a host whatever its load. The mean load solves $b\bar{N}(1 - \bar{N}/K) - d\bar{N} + c = 0$, that is,

$$\bar{N} = \frac{K(b-d) + \sqrt{K^2(b-d)^2 + 4bKc}}{2b}\,, \tag{S24}$$

which exceeds $N^*$ when $c$ is not small compared with $dN^*$. Births then occur at rate $d\bar{N} - c$ rather than $d\bar{N}$, which slows coalescence. Both effects are captured by replacing $\theta_c$ and $\Lambda$ by

$$\frac{\theta_c}{1 - c/(d\bar{N})} \qquad \text{and} \qquad \frac{\Lambda}{1 - c/(d\bar{N})} \tag{S25}$$

in all expressions. This correction is negligible for $\theta_c \lesssim 10$ with $N^* = 100$, but raises the predicted $\alpha_2$ by about 15% at $\theta_c = 30$, in agreement with simulations of the Barabási–Albert networks.

**Expectations and estimators.** The predictions are expectations of identity probabilities, whereas simulated diversities are averages over snapshots of Hill numbers computed from observed relative abundances. The two differ slightly: the inverse of an average differs from the average of an inverse, and observed relative abundances include each microbe paired with itself, which adds about $1/N$ to the identity probabilities. These differences are largest where diversity fluctuates most, at low immigration, and where diversity is high, respectively.

**Summary.**

| Setting | Inverse Simpson index ($q = 2$) |
| --- | --- |
| Without transmission | exact[a] |
| Complete network, with transmission | exact[a] |
| Number of contacts (degree-based mean field) | approximate[b] |
| Clusters (hierarchical island model) | approximate[b] |

[a] Within the fixed-size approximation. [b] Exact numerical solution available from Eq. (S12).

### II Simulation details

#### II.1 Event selection

At each step of the Gillespie algorithm, the event type is chosen in proportion to the total rate of divisions, deaths, immigrations and transmissions. For divisions and deaths, the host is then chosen in proportion to its total rate, and the species in proportion to its abundance in that host. For immigration, the host and the species are chosen uniformly. For transmission, the donor host is chosen in proportion to its number of contacts, a microbe of the donor in proportion to abundance, and the recipient uniformly among the contacts of the donor; an empty donor transmits nothing.

#### II.2 Burn-in and sampling

All simulations start from the same even state, in which every species has $\lfloor N^*/S \rfloor$ microbes in every host, and are run for a burn-in period before 20 snapshots are recorded. With $\tau = N^*/d$:

- *Complete network without transmission.* Each host relaxes independently, at a rate of order $(1 + \theta_c)$ per drift time. The burn-in lasts $5\tau/(1 + \theta_c)$, and snapshots are spaced by $0.5\,\tau/(1 + \theta_c)$.
- *Complete network with transmission.* The slowest relaxation is that of the whole population, which behaves as one community of $HN^*$ microbes when transmission is strong. The burn-in lasts $5\tau H/(1 + H\theta_c)$, and snapshots are spaced by $0.5\,\tau/(1 + \theta_c)$.
- *Structured networks.* The slowest relaxation rate $\mu$ is the smallest eigenvalue of the linear system of Eq. (S12), computed for each network realization and parameter combination. The burn-in lasts $8\tau/\mu$, and snapshots are spaced by $0.5\,\tau/\mu$.

#### II.3 Networks

**Barabási–Albert networks.** Starting from three fully connected hosts, each new host connects to two distinct existing hosts, chosen with probability proportional to their number of contacts, until $H = 50$. The same 20 realizations are used for all parameter combinations, so that differences between combinations are not due to differences between networks. Hosts are pooled across realizations by exact number of contacts, and values are shown only for numbers of contacts represented by at least 5 hosts.

**Clustered networks.** Hosts are fully connected within each cluster. Contacts between clusters are generated by random pairing of contact endpoints, one per host, followed by exchanges that remove duplicated contacts and contacts within clusters. Networks that are not connected are discarded.

#### II.4 Diversity estimators

Hill numbers are computed in each snapshot from relative abundances, with hosts weighted equally, and averaged over snapshots and replicates. Pairwise between-host diversities are computed for every pair of hosts in each snapshot and averaged over pairs of the same type (same cluster, different clusters, same number of contacts). The diversity between a host and the rest of its network is computed by pairing the host with the equally weighted average composition of the other $H - 1$ hosts. Standard errors are computed across replicates or network realizations rather than across snapshots, because snapshots of the same simulation are correlated. For the effect of the number of contacts, standard errors are computed across hosts with the same number of contacts, pooled over network realizations.

### III Supplementary figures

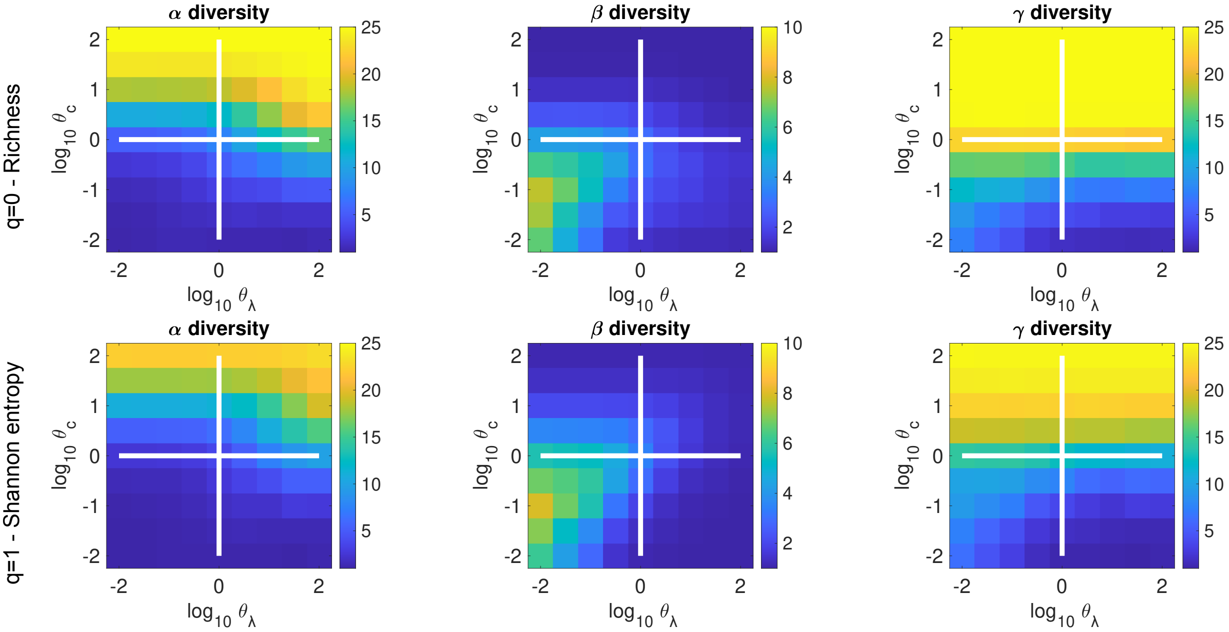


Figure S1: **Richness and Shannon diversity on the complete network.** As Figure 2D–F of the main text, for richness ($q = 0$, top) and the exponential of Shannon entropy ($q = 1$, bottom).

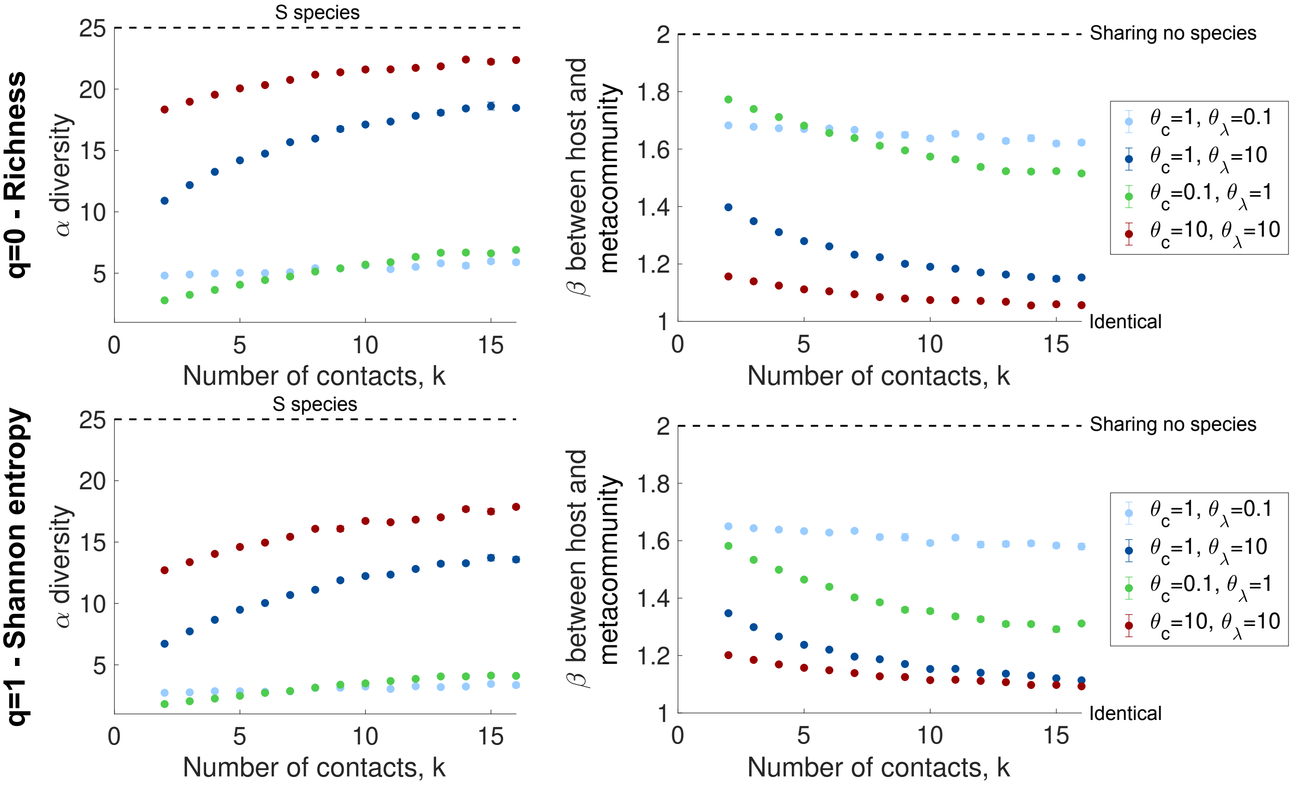


Figure S2: **Effect of the number of contacts on richness and Shannon diversity.** As Figure 3 of the main text, for richness ($q = 0$, top) and the exponential of Shannon entropy ($q = 1$, bottom). The effect of the number of contacts is weaker for richness, because rare species arrive from the environment at the same rate in every host.

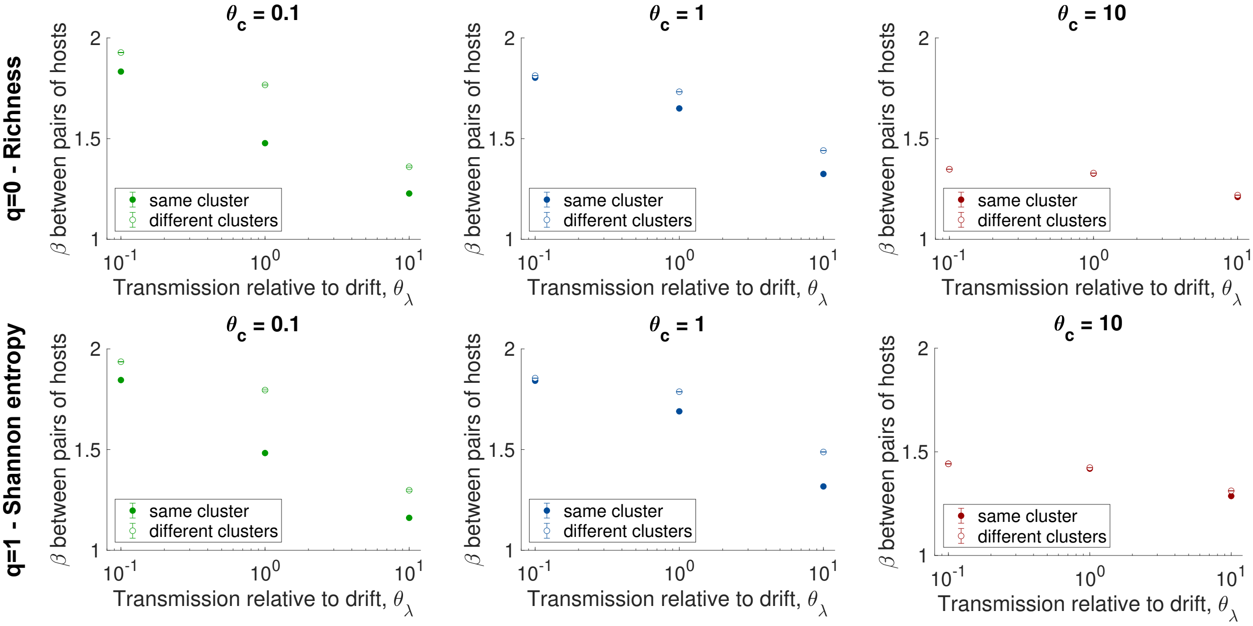


Figure S3: **Effect of clusters on richness and Shannon diversity.** As Figure 4 of the main text, for richness ($q = 0$, top) and the exponential of Shannon entropy ($q = 1$, bottom).
